# *Hospital sink drains harbour species-*rich microbial communities and are enriched in resistance elements

**DOI:** 10.64898/2026.12.16.774252

**Authors:** Gregory E. McCallum, Matthew Kelbrick, Buthaina Al Farsi, Samuel R. Wheatley, Charlie McDonald, Mohammad R. Khan, Ginny Moore, Danielle Mclaughlan, Jonathan Folb, James P. J. Hall

## Abstract

Hospital sink drains are reservoirs of antimicrobial resistance (AMR) and opportunistic pathogens and may act as potential hotspots for the dissemination of clinically-important AMR genes (ARGs). Whilst sink drains have previously been described as harbouring a diverse microbiome, their microbial ecology remains poorly characterised in relation to other habitats. Here, we characterised the microbiome of 14 hospital sink drain traps using shotgun metagenomic sequencing and whole-genome sequencing of isolates, followed by formal comparisons of species richness, diversity, and ARG content with other published sink drain datasets and 50 samples from various published human- and environmental-associated microbiomes. We show that hospital sink drain samples contain a mixture of environmental-associated species and opportunistic pathogens and harbour diverse collection of ARGs, many of which were associated with MGEs. Comparisons with other microbiomes revealed that sink drains are compositionally distinct, with comparable if not greater observed species richness and Shannon diversity to human microbiomes, and lower than more complex environmental habitats such as soil. Strikingly, sink drains harboured amongst the highest ARG burdens and observed ARG-family richness of the habitats tested. Collectively, our findings provide novel insights into hospital sink drains, placing them within a broader microbial ecological context and highlighting their role as reservoirs of diverse microbial populations containing environmental taxa, opportunistic pathogens, and a substantial resistance gene load.

## Introduction

Antimicrobial resistance (AMR) is a growing public health threat, with projections implicating bacterial opportunistic infections of vulnerable individuals as a major contributor to the burden of future AMR [1]. Healthcare-associated infections (HAIs) are a particular risk, as healthcare settings have high rates of infection and antimicrobial use that can select for resistant organisms, while hospitalised patients are often likely to be predisposed to infection. Though pathogens might be transmitted between patients directly, the hospital built-environment can act as a significant opportunistic pathogen reservoir [2, 3]. Patients, visitors, and staff can interact with many surfaces, including bedrails, computer keyboards, floors, and door handles where microbes can be exchanged [4]. Metagenomic surveillance can help to assess the risks and understand the ecology and evolution of microbes in these patient-proximal non-infection habitats.

The largest non-human-microbiome microbial biomass in the hospital built-environment is located in drain traps immediately downstream of wastewater receptacles in showers and basins [5]. Unlike many other built-environment microbiomes, the sink drain and its associated pipework can support significant microbial growth and development of established communities. Inputs of water, organic material, and microorganisms, protection from mechanical cleaning, and water stagnation, allow microbes to persist and replicate within the drainage system. Accumulation of diverse microbes also provides opportunities for species interactions, including the exchange of mobile genetic elements (MGEs) and antimicrobial resistance genes (ARGs) via horizontal gene transfer (HGT) [5–7]. Hospital sink drains have been shown to harbour plasmids carrying clinically important ARGs, with evidence that these plasmids are shared between drain bacteria [6–10]. Thus, sink drains can function more like established microbial ecosystems in which organisms proliferate, interact, and evolve, than other contaminated surfaces that act merely as points for onward transmission. Indeed, sink drains have previously been linked to HAIs [3, 5, 6, 11]. Together, these studies suggest sink drains are more than just reservoirs of opportunistic pathogens — they provide habitats where potential hospital pathogens can acquire multidrug resistance.

Besides opportunistic pathogens, sink drain microbiomes harbour organisms adapted to the environmental niche that are unlikely to or incapable of causing human disease. These species may nevertheless influence community function and the threat posed by the sink drain. Microbial community function is often linked to that community’s taxonomic diversity [12]. Diverse communities can be more difficult for incoming organisms to invade, since available niches are already occupied [13–15], but potentially more susceptible to MGE invasion, since a wider range of host genotypes increases the likelihood of successful MGE-host pairing [16, 17]. Characterising sink drain microbiome diversity could help future risk assessment. Various studies have investigated sink drain microbiome composition, using culture, 16S, and in some cases shotgun and other metagenomics (reviewed by [5]). These have provided some insight into the sink drain microbiome and resistome, identifying clinically relevant ARGs and plasmids and, more recently, longitudinal changes in sink-associated communities [9, 18, 19]. For example, a recent large-scale survey of 287 sink traps across 29 UK hospitals characterised pathogen and ARG burden and its association with sink characteristics [20]. However, the extent to which the features of hospital sink drain communities differ from other environmental and human-associated microbiomes has not been formally explored.

Here we analyse 18 sink trap samples from a Liverpool Hospital Trust, including 14 shotgun metagenomic assemblies and long-read sequencing of 58 isolates. We find a diverse range of taxa, identify the plasmid-borne location of many ARGs present in environmental organisms, and, by comparing our data with a comprehensive set of published metagenomes, find that sink drain metagenomes are distinct from environmental and human-derived microbiomes, with intermediate observed species richness. Given their risks, sink drains warrant increased metagenomic surveillance and exploration of their ecology.

## Methods

### Sink sampling

Samples were taken from sinks in a Liverpool Hospital Trust, with approval for sampling granted by the SPARK Non-Interventional Sponsorship Sub-Committee (REC reference 21/HRA/3267, IRAS 297218), using sterile 50 mL syringes and silicone tubing. Tubing was inserted and the liquid was mixed to detach biofilm by gently aspirating and expelling from the syringe six times. The trap was emptied by aspiration and the contents transferred into a sterile 250 mL Duran bottle. A 3D-printable tube guide was designed (design on GitHub) to pre-bend the silicone tubing at 90° before inserting into the drain to facilitate sampling of back-draining sinks (n=7). SinkSampGuides were printed in polylactic acid using a Creality Ender 3 Max at 0.2 mm layer height. ‘Upgrade’ 14-in-1 dipsticks (Bebapanda) were used to semi-quantitively measure pH, water hardness, alkalinity, and concentrations of lead, copper, iron, chromium, sulphite, chlorine, bromine, nitrate, nitrite, mercury, and fluoride. Samples were also tested for the beta-lactam, tetracycline, sulphonamide, and quinolone antibiotics using QuaTest BTSQ 4in1 rapid test kit dipsticks (Ringbio), with limits of detection of 3, 10, 20, and 8 µg/L (parts per billion), respectively, as established by Rodger *et al.* [21]. Samples were concentrated using a bottle filter with 0.22 µm membranes. Membranes were excised using a sterile scalpel, and retained biomass on each membrane was resuspended in 10 mL phosphate-buffered saline (PBS) and aliquoted into cryovials for storage at -80°C with and without 20% volume/volume glycerol for culturing or DNA extraction, respectively. One sink was sampled twice, four months apart (S02, S24), but as we did not obtain sufficient data when sequencing S24, comparison could not be performed.

### Culturing

Concentrated samples were serially diluted in PBS and spread on Reasoner’s 2A (R2A), MacConkey, and *Pseudomonas* CFC agar (Oxoid) before incubation for 72 hours. Throughout, we incubated at 24°C since this was the approximate median temperature of the sink trap water, and we did not want to bias against temperature-sensitive environmental organisms. Colony-forming units (CFU)/mL were calculated to estimate culturable bacterial abundance. Around 32 colonies per medium per sample were randomly selected, grown in 100 µL nutrient broth (NB, Oxoid) for 48 hours, and spotted (5 µL) onto CHROMagar™ Orientation agar. Colonies with unique morphologies and colour from that sample were selected for 16S rRNA gene sequencing (GENEWIZ, Azenta Life Sciences). Sequences were analysed using BLAST (NCBI), and isolates with unique 16S identities within each sample were selected for whole-genome sequencing. Isolates were grown in 5 mL NB overnight, and DNA was extracted from 500 µL of overnight culture using MasterPure™ Complete DNA and RNA Purification Kit (LGC Biosearch Technologies). DNA was quantified using the Qubit™ dsDNA HS Assay Kit (Invitrogen) and sequenced by Plasmidsaurus (London, UK) using long-read Oxford Nanopore technology with R10.4.1 chemistry.

### Screening for 3^rd^ generation cephalosporin (3GC) and carbapenem resistance

The World Health Organisation regards 3GC-resistant and carbapenem-resistant Enterobacterales to be critical priority pathogens [22]. To investigate the frequency of 3GC- and carbapenem-resistance, concentrated sink samples were serially diluted in PBS and spread onto MacConkey agar plates with and without supplementation of 9 μg/mL meropenem (Sigma-Aldrich), to select for carbapenem-resistant organisms, or 1 μg/mL cefotaxime (Fluorochem), to select for 3GC-resistant organisms [23]. A meropenem concentration higher than the EUCAST breakpoint was selected based on pilot studies to strictly select for highly resistant organisms while suppressing background growth of susceptible bacteria [24]. Plates were checked for growth after 24 and 48 hours, before calculating resistance frequency by dividing CFU/mL count on selective media with CFU/mL on unsupplemented media. To obtain individual resistant isolates, single colonies representing distinct morphotypes were picked from the selective plates and processed as described above.

### Metagenomic sequencing

DNA was extracted from 500 µL concentrated sink trap samples using the FastDNA™ Spin Kit for Soil (MP Biomedicals). DNA was quantified using the Qubit™ dsDNA BR Assay Kit (Invitrogen) and sent to Novogene (Cambridge, UK) for sequencing on an Illumina NovaSeq 6000 2×150 bp paired-end platform (Illumina).

### Whole-genome sequencing data analysis

Raw reads were filtered using Filtlong (v0.2.1) [25] and assembled using Autocycler (v0.4.0) [26]. Five samples (S02-14, S06-43, S06-51, S23-04, and S26-51) failed assembly with Autocycler due to low read-depth and were instead assembled using Flye (v2.9.6-b1802) [27]. Assemblies were polished using Medaka (v2.1.1) [28], and contigs shorter than 500 bp were removed. Assembly completeness and contamination were assessed using CheckM (v1.2.2) [29], and taxonomic classification using GTDB-Tk (v2.6.1) [30] with database version R226 [31]. Full details of assembly, including samples that could not be resolved are discussed in Supplementary Text. Complete, circular contigs were obtained for 53/58 assembled samples.

ARGs were identified using AMRFinderPlus (v4.2.7) with database v2026-05-15.1 [32]. Plasmid contigs were identified using geNomad (v1.12.0) with database v1.9 [33]. Pairwise average nucleotide identity (ANI) comparisons were performed using FastANI [34]. Assemblies were annotated using Bakta (v1.12.0; database v6) [35], and conjugative systems were identified using MacSyFinder (v2.1.3) with CONJscan models [36]. Genome plots were then generated using a custom R script with ggplot2 (v4.0.3) [37].

### Antibiotic susceptibility assays

Sixteen ARG-harbouring isolates were selected for broth dilution assays [38] to compare AMR genotype with phenotype by determining minimum inhibitory concentrations (MICs). Susceptibility to gentamicin, tobramycin, imipenem, cefepime, chloramphenicol, azithromycin, ciprofloxacin, and sodium hypochlorite (bleach), was tested in Mueller-Hinton Broth (VWR) and interpreted against the EUCAST non-species-specific PK/PD breakpoints. Assays were performed using biological triplicate, and the modal MIC was recorded.

### Metagenomic sequencing analysis

Metagenomic reads were quality-filtered and adapter-trimmed using CutAdapt (v4.6) [39], and human reads were removed by alignment to the GRCh38.p14 reference genome using Bowtie2 (v2.5.4) [40] and extraction of unmapped reads using SAMtools (v1.18) [41]. For taxonomic profiling, processed reads were rarefied to 35,351,141 paired-reads per sample using Seqtk (v1.5-r133) [42], and profiled using Kraken2 (v1.17.1) [43] using the default confidence score threshold (0.0) and Bracken (v3.0.1) [44] with the standard index (v20260226, pre-built from https://benlangmead.github.io/aws-indexes/k2). Bracken was run with a minimum a reporting threshold of 0.001% relative abundance.

Non-rarefied processed reads were deduplicated using PrinSeq-lite (v0.20.4) [45] before assembly with metaSPAdes (v4.2.0) [46]. Sample S22 was subsampled to 60% of reads using Seqtk due to computational constraints. Contigs shorter than 1,000 bp were discarded, and ARGs and stress resistance genes were identified in the assemblies using AMRFinderPlus, while plasmid contigs were identified using geNomad.

To quantify resistance gene abundance across our samples, a non-redundant reference database was constructed containing representative alleles of all ARGs and stress resistance genes identified across samples. Representative alleles were selected based on alignment coverage and sequence identity to AMRFinderPlus reference sequences. Further details on generation of the database are provided in Supplementary Text. Rarefied metagenomic reads were mapped against this database using CoverM (v0.7.0) [47], with a minimum read identity and aligned coverage thresholds of 85% and 75%, respectively. Gene abundance was quantified using the CoverM reads_per_base metric (mapped reads divided by gene length), as all samples had equal depth due to rarefaction. Genes with fewer than three mapped reads or with less than 50% gene coverage were considered absent. Overall resistance gene abundance was calculated as the sum of the length-normalised abundances (reads_per_base) of all detected genes per sample.

### Comparison of hospital sink drain microbiome to other microbiomes

To compare hospital sink drain microbial communities with human and environmental microbiomes, other hospital sink drain microbiome datasets were obtained from Constantinides *et al.* (2020) [18] (*n*=9; timepoint 1 for each sink), Kotay *et al.* (2026) [48] (*n*=6; timepoint 1), and Chau *et al.* (2025) [20] (*n=*29; randomly selected), for a total of *n*=50 hospital sink datasets including the 14 presented in this study (Table S3). Five datasets containing >5 million paired reads were randomly selected for each of ten environments in the samples analysed by Nayfach *et al.* (2021) [49] — urban built-environment (surfaces in the New York City subway), freshwater lake, marine, peat, soil, wastewater treatment plant (WWTP), thermal spring, rhizosphere, human gut, and human skin (*n=*50 non-sink datasets total; Table S4). These environments were selected to provide a broad representation of natural, built, and human-associated microbiomes, and we focused exclusively on shotgun-sequenced datasets to enable comparison with our samples.

Reads were processed as described above, using CutAdapt for quality filtering, and Bowtie2/SAMtools for human read removal. Each sample was rarefied to 5 million paired-reads using Seqtk. Taxonomic classification was then performed using Kraken2/Bracken (standard index v20260226), using a minimum reporting threshold of 10 reads. To explore the impact of sequencing effort on observed richness, and to ensure that rarefaction of the datasets did not significantly impact our estimates of richness, we generated rarefaction curves, presented and interpreted in Supplementary Text.

Diversity analyses were performed in R (v4.6.1) [50]. Alpha diversity was assessed using observed species richness and Shannon diversity (vegan v2.7.6) [51]. Differences were assessed using linear models and analysis of variance (ANOVA), followed by pairwise comparisons of estimated marginal means (emmeans v2.0.4) [52], with Tukey-adjusted *P* values. Beta diversity was assessed using Bray-Curtis dissimilarities (vegan) and unweighted UniFrac distances (GUniFrac v1.9) [53]. A phylogenetic tree was generated from the Bracken reports using a customised version of Gracken (v0.1.1) [54] for phylogenetic analysis (Supplementary Text). Principal coordinates analysis (PCoA) was performed on both distance matrices, and differences between environments were assessed using permutational multivariate ANOVA (PERMANOVA; adonis2; 999 permutations). Pairwise PERMANOVA was performed between environments, with *P* values adjusted using Benjamini-Hochberg (BH) method. Homogeneity of multivariate dispersions was assessed using betadisper (999 permutations). Plots were generated using ggplot2.

For ARG profiling, the rarefied datasets were analysed using Resistance Gene Identifier (RGI v6.0.5) in BWT mode against the Comprehensive Antibiotic Resistance Database (CARD v4.0.1) [55]. ARG abundance was normalised by reference gene length and the number of mapped reads and expressed as reads per kilobase per million mapped reads (RPKM). Total ARG burden was calculated as the sum of RPKM values across all detected ARGs, while ARG-family richness was calculated from the number of unique annotated AMR Gene Families. Statistical analyses followed the approach described above for alpha diversity. Differences in total ARG burden were assessed using linear models of log10-transformed values.

## Results

### Hospital sink drain microbial communities comprise a diverse range of environmental organisms and common opportunistic pathogens

To profile the composition of sink drain microbiota, we sampled trap water from 17 hospital sinks across public-facing, patient-facing, and staff-only areas of a Liverpool Hospital Trust (Table S1). Sinks were mainly handwashing basins, but also included a staff kitchen sink, a head wash sink, sluice room sinks, and a sluice. Sink drain water varied greatly in appearance between samples (Supplementary Fig. S1) and frequently contained detectable antibiotic residues, with beta-lactams the most common of the four antibiotic classes tested (9/18 sinks; Table S1, Fig. 1B). Water chemistry was mostly consistent across samples, with only one sink (S10) testing positive for free chlorine and bromine (3 and 5 mg/L respectively, Table S1), potentially indicating recent disinfection. Culturable bacterial abundance varied by six orders of magnitude across the samples, ranging from 900 (S09) to 3.35 x 10^8^ CFU/mL (S07) of concentrated sample on R2A (Supplementary Fig. S2).

**Figure 1.**
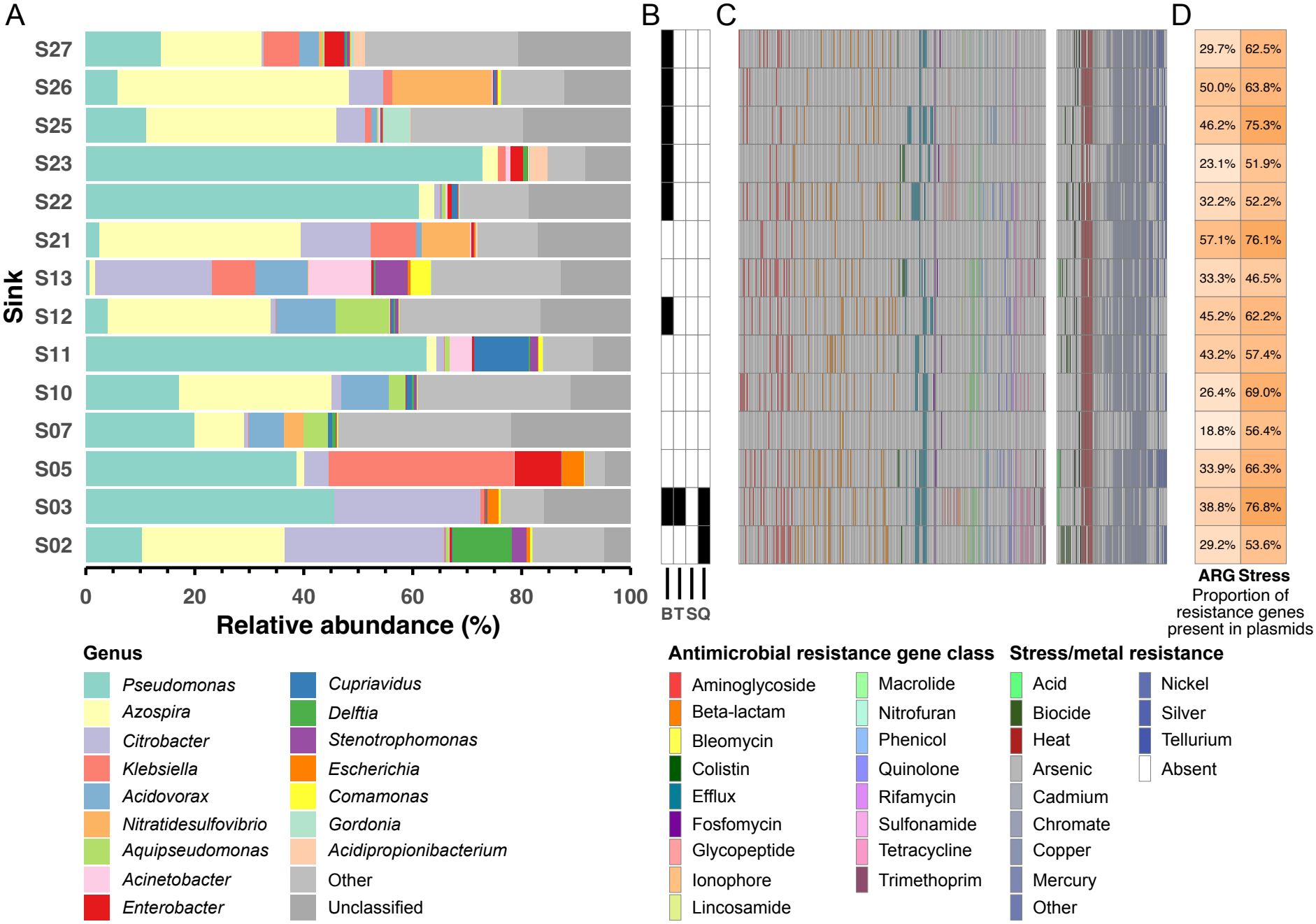
Taxonomic and resistome profiles of hospital sink drain metagenomes. (A) relative abundance of microbial genera in each sink. Genera that were present at <3% relative abundance across all samples were grouped into “Other”. Unclassified shows proportion of reads unclassified by Kraken2 standard index. (B) heatmap showing presence (black) or absence (white) of antibiotic in sink trap water samples (B = beta-lactam, T = tetracycline, S = sulphonamide, and Q = quinolone antibiotics; limits of detection 3, 10, 20, and 8 µg/L, respectively). (C) Presence/absence of antimicrobial resistance genes (ARGs) and stress/metal resistance genes coloured by resistance gene class. Columns indicate different genes. (D) Proportion of ARGs or stress/metal resistance genes located in putative plasmid contigs in the metagenomic assemblies.

Shotgun metagenomic sequencing was successful for 14 of the 18 samples, as DNA yields for the remaining four (S06, S09, S24, and S29) were insufficient (Table S5). Taxonomic profiling revealed a mix of opportunistic pathogens and environmental organisms (Fig. 1A). On average, 87.0±5.7% (mean ± standard deviation) of reads were classifiable. The sink communities were predominantly composed of Pseudomonadota, which accounted for 88.5±7.5% of classified reads (Fig. 1A). At species level, the ubiquitous opportunistic pathogen *Pseudomonas aeruginosa* was detected in all sinks and had the highest mean relative abundance (10.3±14.4%). *Citrobacter freundii* and two unclassified species of *Azospira* were also abundant, each with mean relative abundances between 6-7%. Other abundant species included *Pseudomonas nitroreducens*, *Azospira oryzae* (4.5-5%), and *Klebsiella pneumoniae* (2.9±8.9%; Table S6). Overall, our data show that the sink microbial community harbours a dense, species-rich microbial community comprising of opportunistic pathogens alongside environmental-specific organisms.

### Hospital sink drain microbial communities harbour diverse resistance elements and mobile genetic elements

Sink drain microbiota have previously been implicated as sources of antibiotic-resistant infections. To explore resistance gene content, we screened our assemblies for antimicrobial and stress resistance genes. All sink samples contained many and diverse ARGs (Fig. 1C), although total abundance varied widely (Table S7). Beta-lactam resistance genes were the most common and most abundant, followed by aminoglycoside resistance (abundances of 12.0±26.3 and 10.6±22.5 reads per base respectively, Table S7). Biocide resistance genes — including efflux and quaternary ammonium compound resistance — were detected in all sinks, and assemblies also frequently contained diverse metal resistance genes, most commonly conferring copper resistance, reflecting the prevalence of copper in plumbing (Fig. 1C; Table S7).

Resistance genes are frequently harboured on and mobilised by plasmids. We detected thousands of putative plasmid contigs (388-3,233 per assembly, Table S5). Across all assemblies, 0.6% (*n=*136) of plasmid contigs contained ARGs and 0.9% (*n=*189) contained stress resistance genes, including eight with both. On average, 36.2±10.6% of ARGs and 62.1±9.4% of stress resistance genes per metagenome sample were located in putative plasmid contigs (Fig. 1D).

To resolve the genomic context of ARGs and the hosts of mobile elements we collected and long-read sequenced a panel of diverse isolates. *Pseudomonas* group (including *Aquipseudomonas*) was the most represented genus (*n=*16), followed by *Klebsiella* (*n=*8), *Citrobacter* (*n=*6), *Acinetobacter* (*n=*5), and *Stenotrophomonas* (*n=*2). Single isolates of *Achromobacter*, *Aeromonas*, *Comamonas*, *Elizabethkingia*, and *Enterococcus* were also obtained (Table S2), all genera previously described in hospital sink drains [8, 9, 56]. Despite isolating without specific antibiotic selection, AMR was widespread among these isolates. Most carried multiple chromosomal ARGs (Fig. 2A), ARG-bearing plasmids (Fig. 2B), or multiple plasmids containing ARGs or stress resistance genes (Fig. 2C). At least one ARG was identified in 40/47 isolate genomes, of which 34 contained multiple ARGs. We experimentally tested 16 isolates and found phenotypic resistance was consistent with genotypic predictions (Table S8).

**Figure 2.**
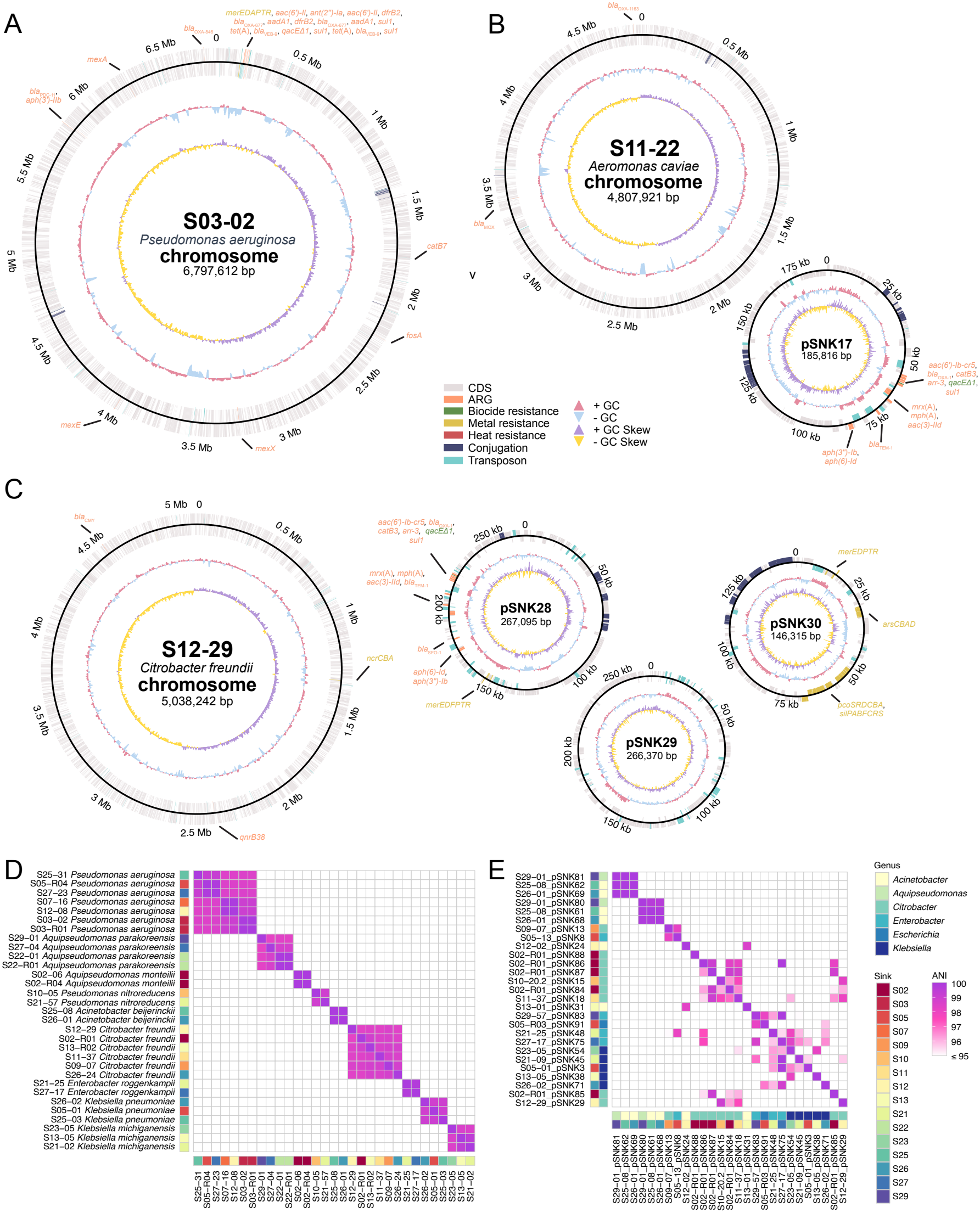
Genome plots of three example isolates selected from the 58 hospital sink drain isolates sequenced in this study, and pairwise average nucleotide identity (ANI) comparisons. Chromosomes and plasmids (if present) are shown with annotated coding sequences (CDSs), antimicrobial resistance genes (ARGs), biocide, metal, and heat resistance genes, conjugation-associated genes, and transposase genes. GC content and GC skew are shown as inner tracks. The isolates shown include (A) a multidrug-resistant opportunistic pathogen, (B) an organism harbouring a multidrug resistance plasmid, and (C) an organism harbouring multiple resistance plasmids. Pairwise ANI comparisons are shown as heatmaps of complete, circular (D) chromosome and (E) plasmid sequences. Only sequences with at least one pairwise ANI value greater than 98% were retained. Heatmap colours represent ANI values (≤95–100%), with rows and columns hierarchically clustered using Euclidean distance and complete linkage. Annotation strips indicate the sink of origin. Host genus annotations are also shown for plasmid sequences.

We were therefore curious as to the overall burden of clinically-relevant antimicrobial resistance in our sink drain microbiome samples. We estimated the culturable proportion on MacConkey agar supplemented with super-breakpoint levels of a carbapenem (meropenem, 9 µg/ml) or a 3GC (cefotaxime, 1 µg/ml). Frequency of resistance varied (Fig. 3): meropenem resistance was generally at low (less than 1%) frequency, but nevertheless detected in 5/13 sinks. Sink S03 was an exception, with 69.7% of CFUs growing on meropenem-supplemented media. This trap was in a sluice used for the disposal of human waste and bodily fluids, potentially providing regular influx of resistant organisms from infections. Eleven additional morphologically distinct isolates recovered from antibiotic-supplemented media were long-read sequenced, representing five genera: *Pseudomonas* (*n=*6, representing five species), *Citrobacter* (*n=*2, both *C. freundii*), *Escherichia* (*E. coli*), *Stenotrophomonas* (*S. riyadhensis*), and *Cupriavidus* (Table S2). Carbapenemase and Extended-spectrum beta-lactamase (ESBL) genes were identified in five isolates. The carbapenemases identified were *bla*_KPC-3_, *bla*_VIM-2_, and *bla*_VIM-4_, while the ESBLs comprised of *bla*_GES-7_, *bla*_SHV-12_, and *bla*_VEB-1_, with both gene classes co-occurring in *C. freundii* S02-R01 (*bla*_KPC-3_ and *bla*_GES-7_, on separate plasmids). Although AMRFinder did not identify carbapenemase or ESBL genes in the *Cupriavidus* isolate S26-R03, screening of Bakta annotations identified an OXA-1206-family class D beta-lactamase. Including these isolates, and consistent with the metagenomic results, 80/366 (21.9%) ARGs were located on plasmid contigs. Of the 95 plasmids identified, 16 contained at least one ARG, including nine classified as multi-drug resistant (encoding resistance to ≥3 antimicrobial classes). Stress resistance genes, mainly conferring heavy metal resistance, were also prevalent in the plasmids (present in 27/95). Together, our isolate whole-genome sequencing results demonstrate widespread and diverse resistance elements, including plasmid-borne resistance, within hospital sink drain microbiota.

**Figure 3.**
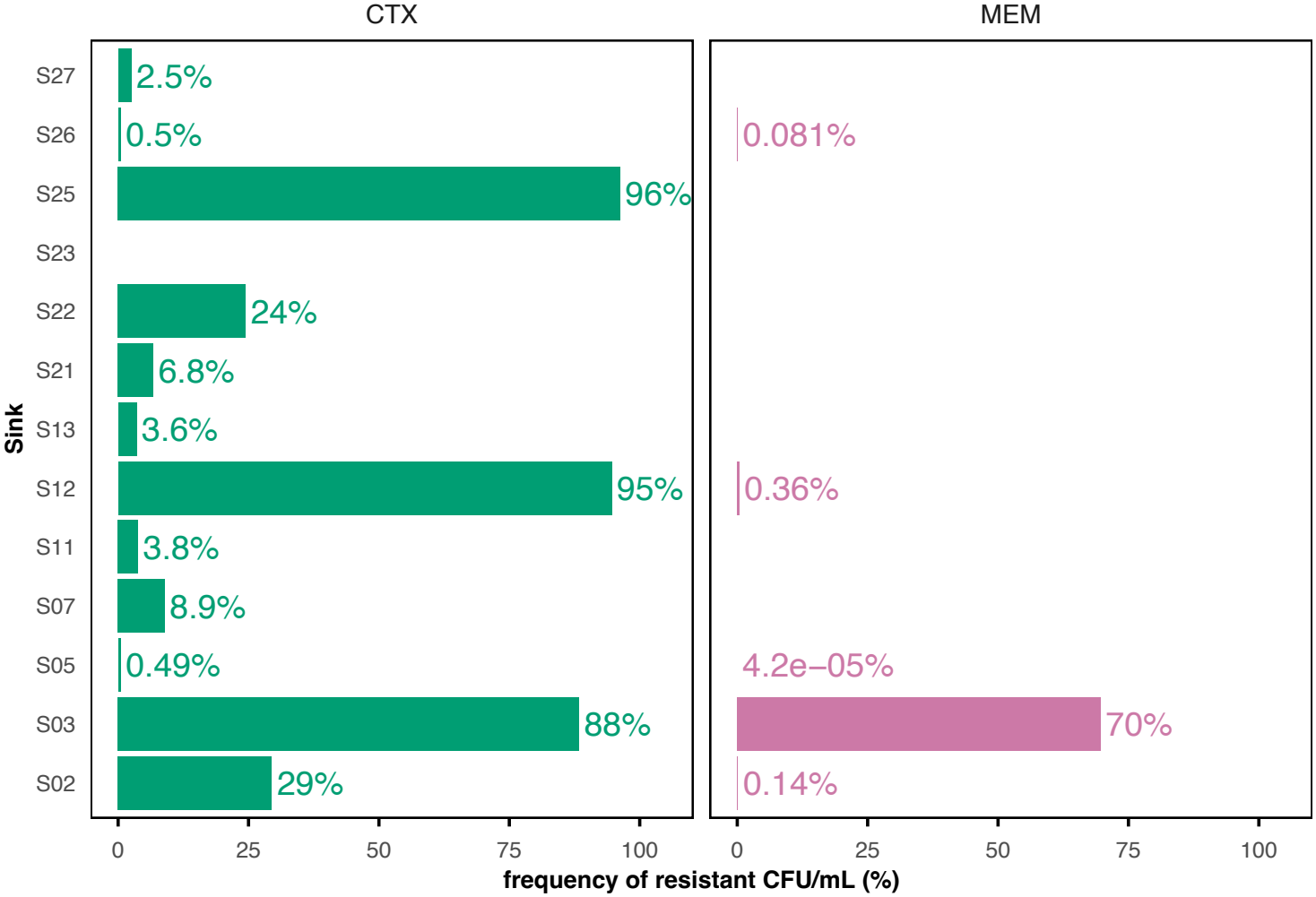
Frequency of cefotaxime and meropenem resistance across 13 hospital sink drain samples. Shown as proportion of colony-forming units (CFU)/mL exhibiting resistance to cefotaxime (CTX, 1 µg/mL) and meropenem (MEM, 9 µg/mL) on MacConkey media. Sink 10 was excluded from calculations as all colony counts fell below the reliable counting threshold.

Several isolates shared high genomic similarity despite originating from different sinks (Fig. 2D; Table S9). *Pseudomonas aeruginosa* isolates S07-16 and S12-08 were nearly identical (chromosomal ANI 99.9999%), with matching chromosome lengths and ARG profiles. Both were also closely related to S03-02 (chromosomal ANI 99.0%), which contained an additional 16 chromosomal ARGs. Another pair of *P. aeruginosa* isolates from different sinks, S25-31 and S27-23, shared 99.1% chromosomal ANI. Other closely related isolates had differing plasmid content, including two *Enterobacter roggenkampii* isolates (S21-25 and S27-17; 99.8% chromosomal ANI), two *Klebsiella michiganensis* isolates from the same sink (S21-02 and S21-09; 99.4%) each with a different plasmid complement, and two *Klebsiella pneumoniae* isolates (S05-01 and S25-03; 99.0%). We also identified highly similar plasmids shared between different species and sinks (Fig. 2E; Table S10). An identical 3.6 kb plasmid was present in *Acinetobacter beijerinckii* isolates S25-08 and S26-01, and in *Pseudomonas parakoreensis* isolate S29-01. Another 12 kb plasmid was also present in the same three isolates with 99.9% ANI. Highly related isolates across multiple sinks suggests that closely related lineages can persist and disseminate throughout the hospital sink drain microbiome rather than being confined to individual sinks, while differences in plasmid content speaks to dynamic plasmid turnover and potential HGT within the sink drain microbiome.

### A global profile of hospital sink drain microbial communities shows that sink drain communities are distinct to human and environmental microbiomes

The sink drain microbiome has previously been described as ‘diverse’, but formal comparisons of its richness, species composition, and ARG content with those of other microbial habitats are required [5, 56, 57]. We therefore compared our samples with similar published data from other hospital sink drains and from other microbiomes (Tables S3 and S4). Unlike many of the environmental samples (rhizosphere, soil, marine, freshwater, peak, wastewater, and thermal springs) the majority of hospital sink drain microbiome reads were classifiable, suggesting that dominant sink-associated organisms are generally well represented in the Kraken2 database and hence relatively well described (Fig. 4B; Table S11). Consistent with our samples, Pseudomonadota dominated across the sink samples, accounting for 80.5±17.0% of classified reads, followed by Actinomycetota (12.3±15.9%; Fig. 4A).

**Figure 4.**
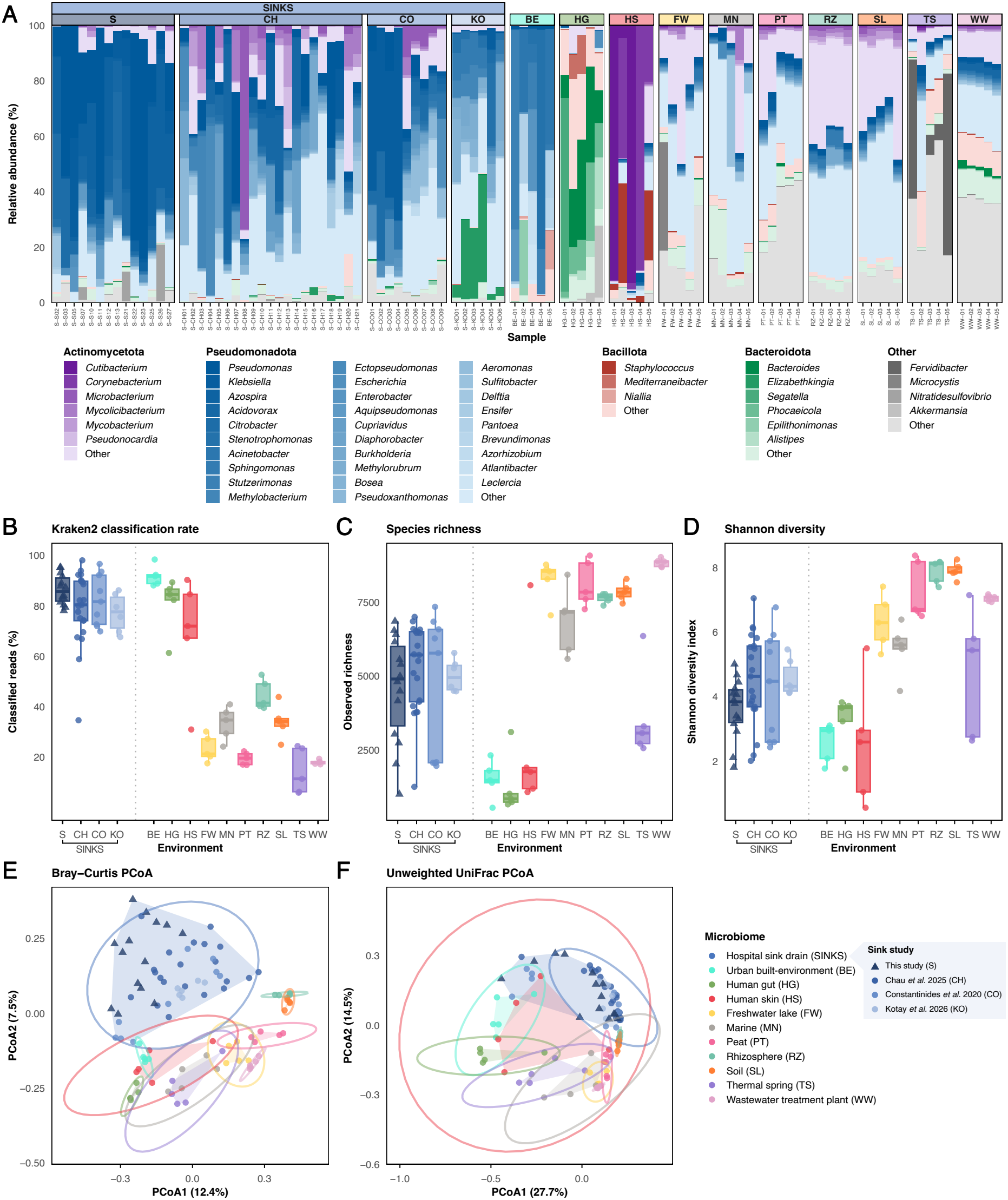
Comparison of hospital sink drains with other environmental and human microbiomes. (A) Genus-level relative abundance for each sample, grouped by environment, shown as stacked bar plots showing proportions of total classified reads. Genera contributing <10% of reads in all samples were grouped as “Other”. Phyla containing ≤2 genera meeting the 10% abundance threshold were grouped as “Other” phyla. (B) Boxplot of proportion of reads classified by Kraken2 for each sample. (C) Observed species richness and (D) Shannon diversity index, shown as boxplots grouped by environment. Boxplots show the median and interquartile range, with whiskers extending to 1.5 × interquartile range. Individual points represent samples. (E) Bray-Curtis Principal Coordinates Analysis (PCoA) and (F) unweighted UniFrac PCoA, showing differences in community composition between samples. Shaded polygons represent convex hulls encompassing samples within each environment; ellipses represent 95% confidence ellipses.

Observed species richness varied across environments (ANOVA, *F*_10,89_ = 18.8, *P* < 0.001). Hospital sink samples had a mean richness of 4,925±1,687 species, higher than the urban built-environment (1,502±651, *P* = 0.000289) and human gut (1,269±1,036, *P* = 0.00007), but lower than freshwater, peat, rhizosphere, soil, and WWTP samples (all *P* ≤ 0.009; Table S12). Although richness varied substantially between individual sinks, it was similar across the four sink studies (all pairwise sink study comparisons *P* ≥ 0.98; Fig. 4C; Tables S11 and S12). Shannon diversity analysis showed a similar overall pattern (Fig. 4D; Tables S11 and S12). Some environmental samples required greater sequencing depth to saturate collection curves (Supplementary Fig. S3), however qualitatively similar patterns were observed when analysing without rarefaction (Supplementary Fig. S4; discussed in Supplementary Text).

Comparing microbiomes with one another (beta diversity analysis) showed that hospital sinks had a distinct composition (Bray-Curtis dissimilarity Fig. 4E; PERMANOVA *R*^2^ = 0.324, *P* = 0.001; pairwise BH-adjusted *P* ≤ 0.17 for all comparisons; Table S14), which remained evident, although less pronounced, using phylogeny-aware presence-absence methods (unweighted UniFrac; Fig. 4F; PERMANOVA *R*^2^ = 0.432, *P* = 0.001; BH-adjusted *P* ≤ 0.05; Table S14). Samples could be separated by sink study (discussed in Supplementary Text; Supplementary Fig. S5). Multivariate dispersion also differed significantly among environments (Bray-Curtis and unweighted UniFrac both *P* = 0.001), indicating that differences in within-environment dispersion may contribute to the observed PERMANOVA results.

To contextualise ARG diversity, we estimated abundance and richness using read-based profiling (Fig. 5). Hospital sinks had the highest mean ARG burden at 1,637±1,857 RPKM per sample (Fig. 5A; Table S11). Other human sites (gut, skin) and the built-environment also showed relatively high average burden (1336±444, 726±498, and 618±366 RPKM, respectively, all *P* > 0.08 when compared with sinks), while other environments had substantially lower burdens, with thermal springs the lowest (8±4; all *P* ≤ 0.0001; Table S12). Sinks also had the highest ARG-family richness, with a mean of 65±14 families per sample (Fig. 5B; Table S11), significantly exceeding several other environments (Table S12).

**Figure 5.**
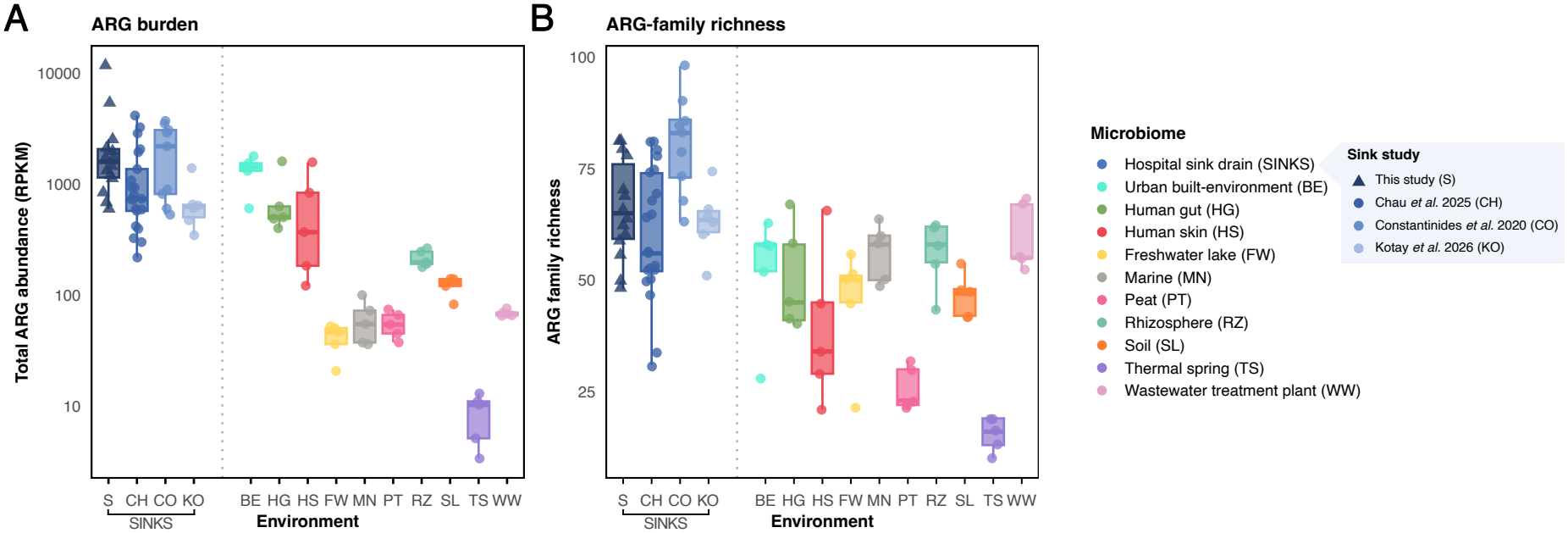
Abundance and alpha diversity of resistomes across different microbiome samples. (A) Total antimicrobial resistance gene (ARG) burden calculated as total reads per kilobase million (RPKM) for each sample after mapping against the Comprehensive Antibiotic Resistance Database, (B) ARG-family richness showing number of different ARG families present in each sample, shown as boxplots grouped by environment. Boxplots show the median and interquartile range, with whiskers extending to 1.5 × interquartile range. Individual points represent samples. Note log scale in panel A.

Overall, these comparisons reveal that hospital sink drains are diverse ecosystems with compositions distinct from other environments, generally higher alpha diversity than other human-associated microbiomes, but lower diversity than environmental microbiomes. Additionally, the high burden and richness of ARGs in the sink drain microbiome relative to other environments indicates the capacity of this habitat to be an exceptional reservoir of clinically-impactful resistance traits.

## Discussion

Despite increasing recognition of hospital sink drains as reservoirs of AMR and opportunistic pathogens [5, 6, 11, 58], much of the work on this habitat has focussed on individual pathogens, outbreaks, or specific ARGs, meaning their microbial communities have largely been considered through the lens of specific risks. Metagenomics enables investigation of the sink drain as a microbial ecosystem, allowing insights into clinically important organisms and ARGs alongside their broader community [5, 9, 18, 20]. Here, we characterised 14 newly-generated hospital sink drain metagenomes and placed this habitat in a broader ecological context by comparison with published hospital sink datasets and other human and environmental microbiomes. Sink drain microbiomes were found to be compositionally distinct from other microbiomes, with high taxonomic diversity and a substantial ARG burden. Together with the recovery of long-read-sequenced isolates and MGE-associated ARGs, our findings support hospital sink drains as diverse microbiomes in which environmental and clinically relevant organisms coexist.

Hospital sink drain microbiomes have previously been compared to other bacterial communities in the hospital environment or residential areas. For example, hospital drain microbiomes were found to be distinct from those of residential sites [57], and have lower alpha diversity compared to door handles [59] or bed rails [60], while comparisons with corresponding patient samples enabled strain-level matches between sink and gut microbiome in a neonatal intensive care unit [61]. By comparing a wider range of habitats from published datasets using the same analysis pipeline, our study further contextualises the species diversity of the hospital sink drain microbiome. Despite its relatively small and constrained setting, the sink drain microbiome harbours a level of species diversity between less diverse human and more diverse environmental habitats, potentially reflecting the combination of continuous water availability, accumulation of organic material, connection with other plumbing elements, and repeated inputs from both human and environmental sources during hand-washing or disposal of liquids [5, 9, 62]. Resident organisms included those associated with environmental and aquatic habitats, such as the *Azospira* spp., which include metabolically-versatile organisms capable of nitrate and perchlorate reduction [63], alongside taxa associated with human infection such as *Pseudomonas aeruginosa* and *Klebsiella* spp. [9, 18, 56]. Merely detecting opportunistic pathogens does not mean that the sampled sink could act as a source of infection, but the prevalence and repeated occurrence of these organisms highlights the potential risks posed by droplet-mediated dissemination from sinks [64, 65] and wastewater disposal, and provides further ecological context to opportunistic pathogen evolution [6, 11, 66]. Meanwhile, environmental organisms may have little direct relevance to infection, but could influence the establishment and persistence of other community members, including pathogens [13, 67, 68] and ARG-harbouring MGEs [69]. *Citrobacter freundii*, non-*aeruginosa Pseudomonas*, and *Aeromonas* spp. — rare human pathogens but abundant in our samples — were frequently detected and carried substantial ARG burdens, highlighting the potential role of environmental reservoirs of clinically relevant ARGs [70, 71].

Our samples were replete in resistance, identified through both whole-community metagenomic and isolate whole-genome sequencing, alongside selected phenotypic characterisation. It is perhaps unsurprising that we found ARGs to various clinically important antibiotics in our samples [5, 72], and though the presence of ARGs alone does not demonstrate a direct causal role in infections, our work provides further evidence that this habitat could be the predominant environmental reservoir of resistance in hospital settings. Isolate genomes further demonstrate that resistance was represented among viable bacteria, and shows the role of MGEs in ARG dynamics, with >22% of isolate ARGs located in plasmid contigs. A standout example is *E. coli* S05-R03, which harboured a huge (532-kb) putatively conjugative IncHI2/HI2A plasmid containing eleven predicted ARGs covering seven different classes of antibiotics (aminoglycosides, beta-lactams, colistin, macrolides, rifamycin, sulphonamides and trimethoprim), as well as metal/metalloid resistance operons (arsenic, copper, mercury, tellurium), and genome defences (Thoeris Type III, RM Type IV, PrrC, CBASS Type III). These observations do not demonstrate by themselves that HGT is occurring within the sampled sinks, but they do identify that genetic components required for such transfer (i.e. conjugative machinery) are present, and support previous reports of plasmid-borne sink drain ARGs transferring within this ecosystem [6, 7]. Recent work suggesting that the sink drain resistome is relatively decoupled from the corresponding microbiota is also consistent with a prominent role for HGT in this habitat [73]. Further work to genetically and phenotypically characterise these elements is underway.

Several questions remain regarding the stability and epidemiological significance of these communities, as well as the main drivers of AMR in this ecosystem. We could not distinguish between persistent members of the sink microbiome and organisms introduced recently and present only transiently. We took a single water sample from each sink, and though our protocol enabled collection of some detached biofilm, we cannot partition between the planktonic and biofilm phase. And although our broader comparison provides perspective on the ecological position of hospital sink drains, whether and how their diversity contributes to the persistence or dissemination of AMR remains unclear [58]. Longitudinal metagenomics would reveal the dynamics of taxa, ARGs, and plasmids, and establish whether changes in composition are associated with changes in ARG burden. Previous studies using either culture- or 16S rRNA amplicon sequencing-based methods [8, 56, 59, 73–75], or shotgun metagenomics [9, 48, 60], have found that communities are generally stable, but can fluctuate unpredictably or in response to stresses. Similarly, although it was beyond our scope, integrating environmental sampling with clinical isolates would be necessary to establish whether organisms or MGEs detected in the sinks sampled here were linked to healthcare-associated transmission. Some studies have attempted such attribution, including a 2018 whole-genome sequencing-based study that found shared plasmids in environmental- and patient-isolates, and a 2023 sink metagenomes study that found many shared ARGs and high ANI similarity between the isolates and metagenome-assembled genomes [76]. Experimental systems, such as those developed by Ledwoch *et al.* [77] and Burgos-Garay *et al.* [67], could be used with our samples to experimentally investigate the role of persistence, invasion, and HGT in driving AMR within the hospital sink drain.

## Conclusions

Overall, our results place hospital sink drains within a broader microbial ecological context and further characterise them as distinct and diverse microbial communities containing environmental organisms, opportunistic pathogens, and a substantial resistome. Hospital sink drains are a diversity hotspot in the hospital built environment, and warrant consideration as both potential point sources for infections and theatres of AMR evolutionary ecology within healthcare settings.

## Author contributions

Conceptualization: GEM, GM, JF, JPJH. Data Curation: GEM, BAF, SW, JPJH. Formal Analysis: GEM, SW, BAF, JPJH. Funding Acquisition: JPJH. Investigation: GEM, MK, BAF, SW, CM, MRK. Methodology: GEM, BAF, CM, MRK, JPJH. Resources: DMcL, JF. Visualization: GEM. Writing — original draft: GEM, JPJH. Writing — review and editing: all authors.

## Data availability

Raw sequencing data and assembled genomes generated for this study are available from NCBI BioProject accession PRJEB130366. Other data and code used are available at https://github.com/gregmcc97/SinkSamp_metagenomes.

