## Supplementary Text and Figures for "*Hospital sink drains harbour species-*rich microbial communities and are enriched in resistance elements"

***Correspondence:** James P. J. Hall: J.P.J.Hall@liverpool.ac.uk; Gregory E. McCallum: G.E.McCallum@liverpool.ac.uk

### ***Supplementary Text***

Additional detail to the methods described in Materials and Methods and Results sections of the main text:

#### ***Methods: Whole-genome sequencing data analysis***

Raw Oxford Nanopore reads were quality-filtered using Filtlong (v0.2.1) [1], removing reads shorter than 1,000 bp and the 5% lowest-quality reads. Filtered reads were assembled using Autocycler (v0.4.0) [2], which generates consensus assemblies from multiple assemblers. The workflow used eight different assemblers across four subsets of reads and was executed using the Automated Autocycler Bash script [2].

Five samples (S02-14, S06-43, S06-51, S23-04, and S26-51) could not be assembled using Autocycler due to insufficient read depth. These samples were instead assembled using Flye (v2.9.6-b1802) [3] with the parameters --nano-hq --read-error 0.03. All assemblies were polished using Medaka (v2.1.1) [4] with the r1041_e82_400bps_sup_variant_v4.2.0 model, and contigs shorter than 500 bp were excluded from final assemblies.

The assembly for strain S05-01 (*Klebsiella pneumoniae*) contained eight complete, circular contigs, three of which were identical to three out of four complete contigs (one chromosome and two plasmids) in S05-13 (*Enterobacter kobei*). It was therefore inferred that a mixed population had been sequenced in S05-01, and these three putatively contaminating contigs were manually removed from S05-01. Additionally, the genome for S10-20 contained four complete, circular contigs, made up of a *Comamonas tsuruhatensis* chromosome and a plasmid from other species in the Comamonadaceae family, as well as a *Citrobacter freundii* chromosome and *Citrobacter freundii* plasmid. Again, it was inferred that this represented a mixed population, and S10-20 was manually split into two separate strains (S10-20.1 and S10-20.2). Out of 50 genome assemblies, two (S02-08 and S06-51) were discarded for contamination that could not be resolved (>10% contaminated), and one (S06-43) was discarded for lack of completeness (<90%) (Table S2). The remaining assemblies all passed QC, and 53/58 were composed of fully complete, circular contigs.

Eight isolates presented in Table S2 were obtained from a pilot sink sampling study designed to develop and refine the collection protocol. This study investigated *Pseudomonadaceae* obtained from five sinks from a non-hospital setting. Samples were collected and colonies isolated on *Pseudomonas* CFC agar as described in Materials and Methods, and selected isolates were sequenced by MicrobesNG (Birmingham, UK) using Illumina NextSeq 2000 (2x150 bp) and in-house ONT R9.4.1 approaches. Hybrid assemblies were performed using Unicycler v0.5.1 [5].

#### ***Methods: Metagenomic sequencing analysis – resistance gene abundance estimation***

To construct a reference database representing the resistance genes in our metagenomes, all ARGs and stress resistance genes identified by AMRFinderPlus across the assemblies were first aggregated to generate a list of unique genes. For each gene, the occurrence with the highest alignment coverage and sequence identity to the corresponding AMRFinderPlus reference sequence was selected as the representative allele. The corresponding nucleotide sequence was extracted from the assembly and incorporated into a non-redundant resistance gene reference database containing one representative sequence per unique resistance gene.

Rarefied metagenomic reads (the same reads used for taxonomic profiling) were mapped against this resistance gene reference database using CoverM (v0.7.0) [6] with the coverm contig command. Minimum read identity and aligned read coverage thresholds were set to 85% and 75%, respectively. Gene length, mapped read count, covered bases, and reads-per-base values were calculated for each resistance gene in each sample.

As all samples were rarefied to an equal sequencing depth prior to abundance estimation, gene abundance was normalised for gene length only using the CoverM reads_per_base metric (mapped reads divided by gene length in base pairs). Genes with fewer than three mapped reads or with less than 50% gene coverage (covered bases divided by gene length) were considered absent and assigned an abundance of zero. Overall resistance gene abundance for each sample was calculated as the sum of the length-normalised abundances (reads_per_base) of all detected genes.

#### ***Methods: Comparison of hospital sink drain microbiome to other microbiomes***

Taxonomic profiles were generated from genus-level Bracken abundance estimates and converted to MetaPhlAn-style taxonomic names using kreport2mpa.py from KrakenTools (v1.2.1) [7]. Genera reaching ≥10% relative abundance in at least one sample were retained individually, with all other genera grouped as “Other”. Phyla containing two or fewer qualifying genera were assigned to an “Other” phylum category, while their qualifying genera were retained individually. Profiles were visualised as stacked bar plots, with samples grouped by microbiome environment.

The Gracken v0.1.1 source code was modified to ensure taxon names containing characters incompatible with Newick parsing were handled correctly. Apostrophes and other Newick-reserved characters (', :, ;, (, ), [, ]) in species names were replaced with underscores before writing the species abundance table and phylogenetic tree. This was required for compatibility with the ape R package [8] when importing the resulting Newick tree. The modification was limited to sanitisation of taxon names prior to export and did not alter taxonomic assignments or abundance estimates.

All datasets were rarefied to 5 million paired-reads prior to the diversity analyses, as the lowest sequencing depth for the samples was just over 5 million. To investigate the contribution of sequencing depth to estimated community richness, species accumulation curves were produced for each sample. Kraken2 was performed on the full, non-rarefied datasets, and the outputs were shuffled and subsampled to different sequencing depths.

The subsampled outputs were then converted into Kraken2 reports using KrakenTools (make_kreport.py), followed by Bracken (threshold 10) and estimation of species richness.

#### ***Results: A global profile of hospital sink drain microbial communities shows that sink drain communities are distinct to human and environmental microbiomes.***

When comparing samples from the sink studies alone, the Constantinides *et al.* study had the lowest average species richness at 4,558±2,425, compared to 5,282±1,472 in the Chau *et al.* study samples which were the highest (Table S11). Sink samples from the Kotay *et al.* study had the most similar species richness values between samples. The Kotay *et al.* study was conducted in the USA, compared to the other samples which were all from hospitals in the UK, which may explain this slight disparity.

Comparing beta diversity in the sink studies alone, the three UK-based studies (ours, Constantinides *et al.*, and Chau *et al.*) each formed distinct clusters but showed some overlap during Bray-Curtis analysis (Supplementary Fig. S5). PERMANOVA showed a significant effect of sink study on community composition ($R^2 = 0.220$, $P = 0.001$), with all pairwise comparisons between sink studies also significant (BH-adjusted $P = 0.001$, Table S14). Sinks from the USA-based Kotay *et al.* study clustered separately from the UK-based studies, with the largest pairwise differences observed between Kotay *et al.* and our study ($R^2 = 0.281$), and between Kotay *et al.* and Constantinides *et al.* ($R^2 = 0.286$). These results could indicate differences in hospital sink drains in different counties, although as sample handling and processing protocols are confounded with this geography, more samples would need to be generated and included to reveal this in any detail. Multivariate dispersion also differed significantly between sink studies ($P = 0.0013$), indicating that differences in within-study dispersion may contribute to the observed PERMANOVA results.

As we rarefied to 5 million paired-reads for the diversity analyses and were comparing microbiomes that had varying levels of rare taxa, to assess the impact of sequencing depth to estimated species richness, rarefaction curves were generated for all samples (Supplementary Fig. S3). Samples from WWTP, rhizosphere, peat, soil, and freshwater lake had reached plateau or near plateau by 5 million read pairs. Some environments such as thermal spring continued to show increases in observed species richness beyond 20 million read pairs (Supplementary Fig. S3), likely due to containing many rare taxa. Diversity analyses were performed on full, non-rarefied datasets and the same patterns in Shannon diversity index, and beta-diversity were seen (Supplementary Fig. S4). Observed species richness was higher in all samples compared to the analyses on the rarefied datasets, but the same pattern was observed with the exception that thermal springs were now comparable to the other environmental-associated microbiomes compared (Supplementary Fig. S4; Tables S13 and S15).

#### *References*


1. Wick RR. Filtlong. 2021. 2021.
2. Wick RR, Howden BP, Stinear TP. Autocycler: long-read consensus assembly for bacterial genomes. *Bioinformatics* 2025;**41**:btaf474. https://doi.org/10.1093/bioinformatics/btaf474
3. Kolmogorov M, Yuan J, Lin Y, et al. Assembly of long, error-prone reads using repeat graphs. *Nat Biotechnol* 2019;**37**:540–546. https://doi.org/10.1038/s41587-019-0072-8
4. Oxford Nanopore Technologies. medaka. 2025. 2025.
5. Wick RR, Judd LM, Gorrie CL, et al. Unicycler: Resolving bacterial genome assemblies from short and long sequencing reads. *PLOS Comput Biol* 2017;**13**:e1005595. https://doi.org/10.1371/JOURNAL.PCBI.1005595
6. Aroney STN, Newell RJP, Nissen JN, et al. CoverM: read alignment statistics for metagenomics. *Bioinformatics* 2025;**41**:btaf147. https://doi.org/10.1093/bioinformatics/btaf147
7. Lu J, Rincon N, Wood DE, et al. Metagenome analysis using the Kraken software suite. *Nat Protoc* 2022;**17**:2815–2839. https://doi.org/10.1038/s41596-022-00738-y
8. Paradis E, Schliep K. ape 5.0: an environment for modern phylogenetics and evolutionary analyses in R. *Bioinformatics* 2019;**35**:526–528. https://doi.org/10.1093/bioinformatics/bty633

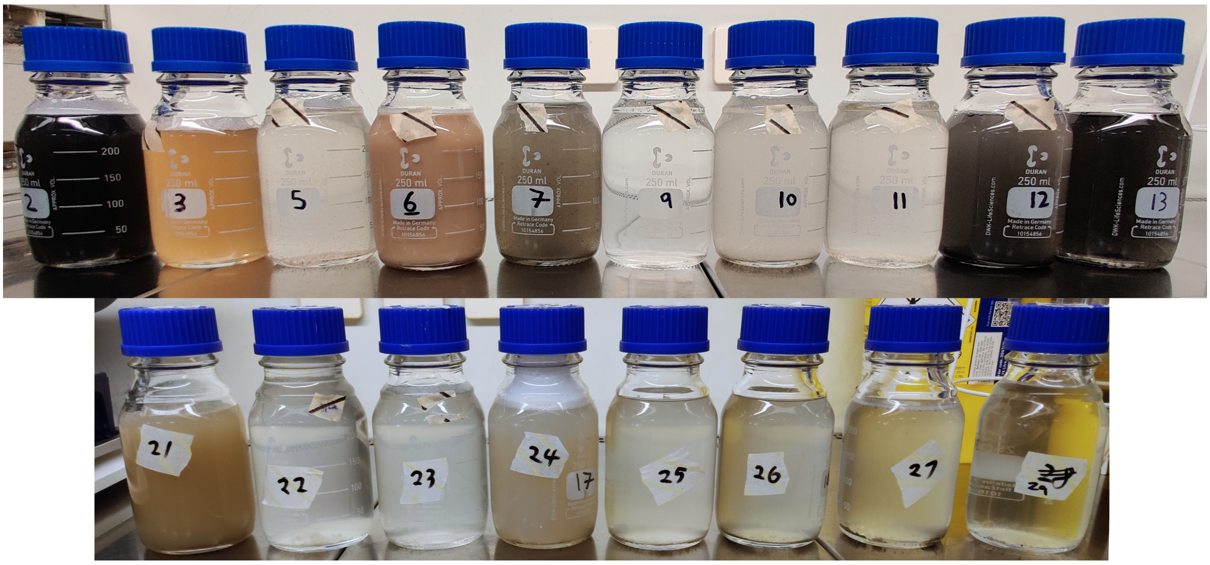


**Supplementary Figure S1.** Photograph of raw sink trap water samples before processing. Numbers on the bottles indicate sink sample number, corresponding to sink names S* in this study.

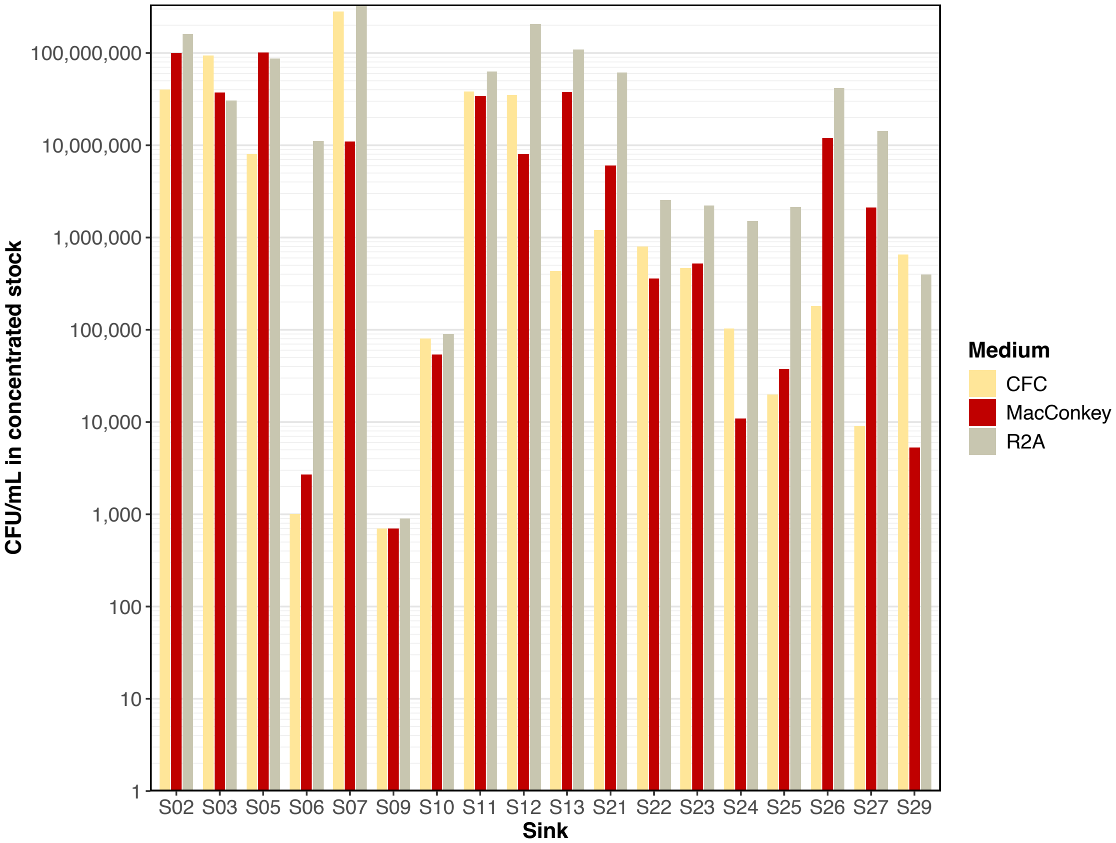


**Supplementary Figure S2.** Culturable bacterial abundance in sink trap water samples. Calculated colony-forming units (CFU)/mL from serial dilution plates of concentrated sink trap water samples cultured on Reasoner's 2A (R2A), *Pseudomonas* CFC, and MacConkey agar. Colony counts for sinks S21–S29 were estimated from frozen glycerol stocks.

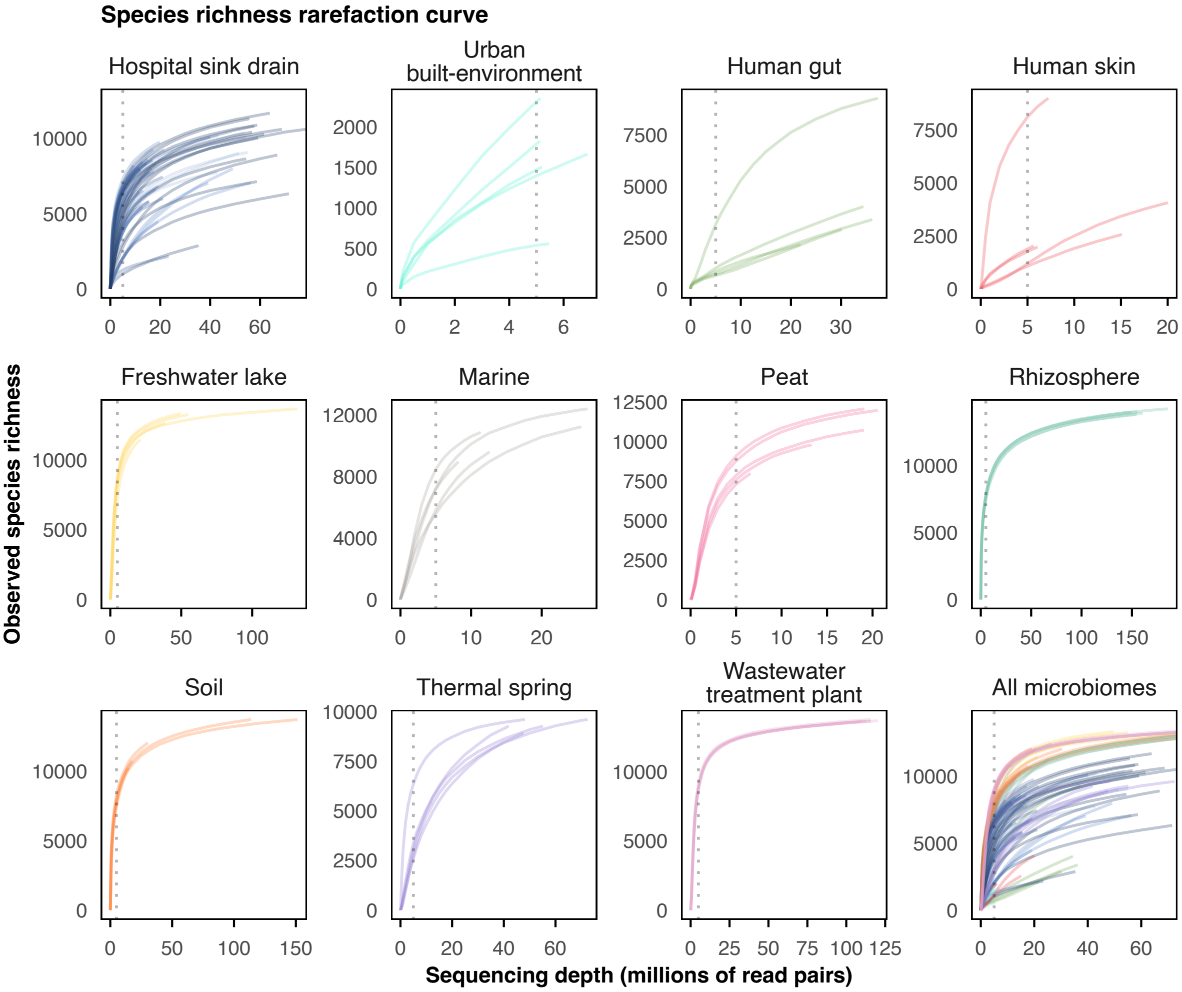



**Supplementary Figure S3.** Species richness rarefaction curves across microbiomes. Curves show observed species richness at increasing sequencing depths for individual samples, with panels representing different microbiome environments. The final panel shows all curves from all microbiome environments on one plot. Each line represents an individual sample. The x-axis shows sequencing depth in millions of read pairs. Vertical grey dotted lines on each plot show a sequencing depth of 5 million read pairs that was used for rarefaction for the diversity analyses.

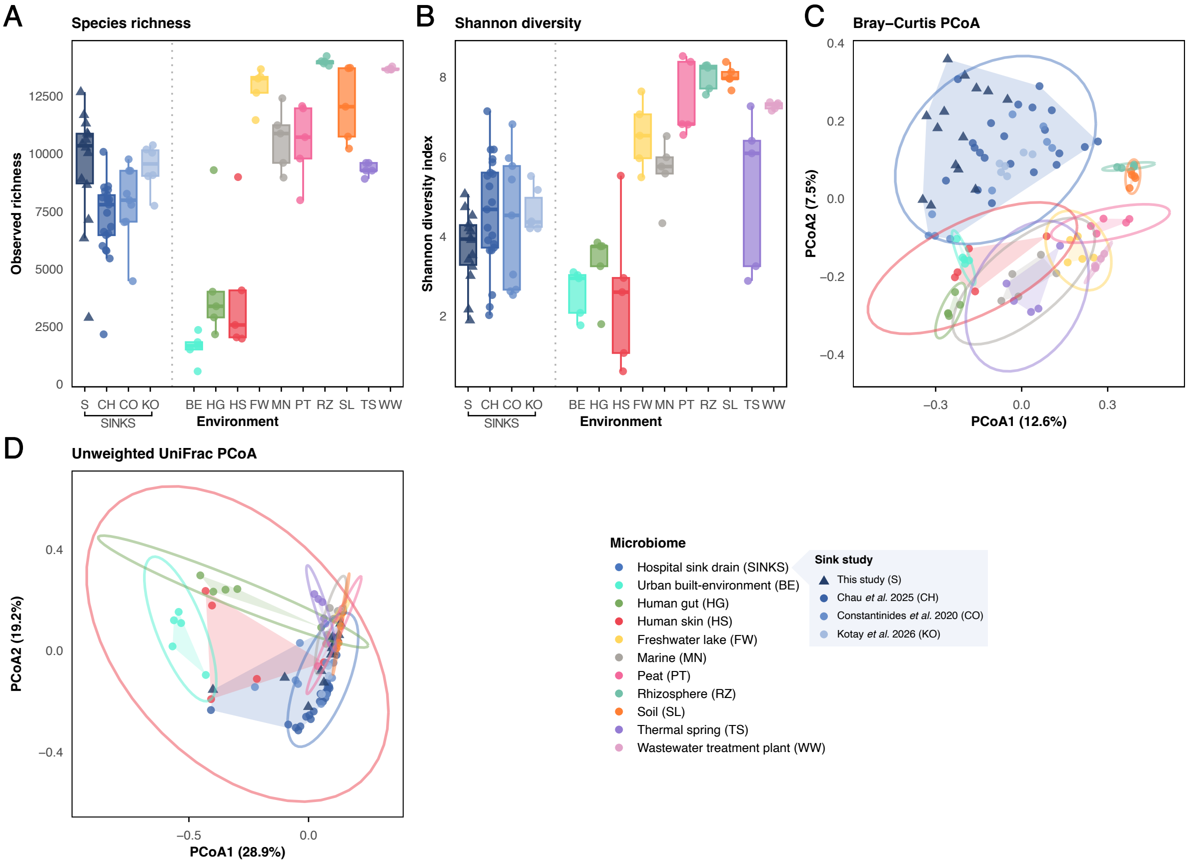


**Supplementary Figure S4.** Comparison of hospital sink drains with other environmental and human microbiomes, without rarefaction of the datasets. (A) Observed species richness and (B) Shannon diversity index, shown as boxplots grouped by environment. Boxplots show the median and interquartile range, with whiskers extending to 1.5 × interquartile range. Individual points represent samples. (C) Bray-Curtis Principal Coordinates Analysis (PCoA) and (D) unweighted UniFrac PCoA, showing differences in community composition between samples. Shaded polygons represent convex hulls encompassing samples within each environment; ellipses represent 95% confidence ellipses.

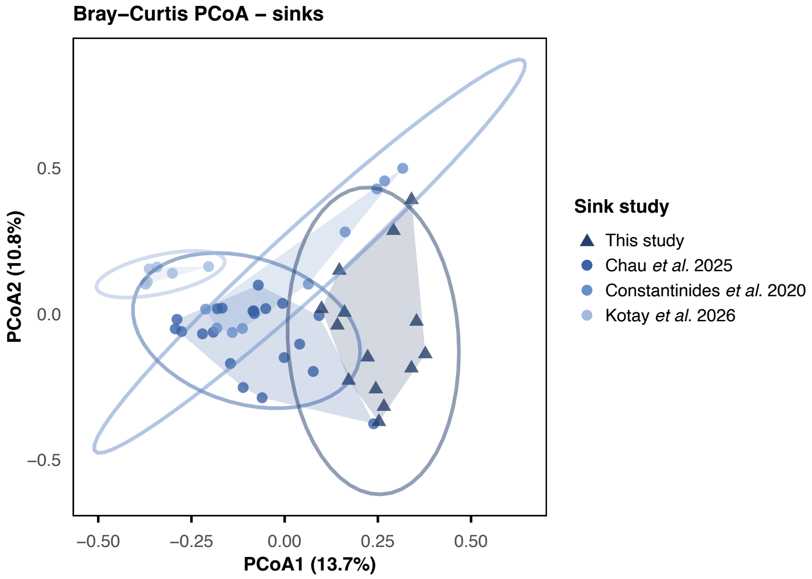


**Supplementary Figure S5.** Bray-Curtis Principal Coordinates Analysis (PCoA) showing differences in community composition between hospital sink drain samples from different studies. Shaded polygons represent convex hulls encompassing samples within each environment; ellipses represent 95% confidence ellipses.
